# Mechanistic Insights into Fusion Inhibitor Architecture Enable Rational Design of Functional Antiviral Lipopeptides

**DOI:** 10.64898/2026.12.29.777340

**Authors:** Anirban Das, Kim Handrejk, Davide Lacarbonara, Katharina S. Schmitz, Mare H. L. Verbruggen, Azmain Alamgir, Anne Moscona, Rory D. de Vries, Rik L. de Swart, Matteo Porotto, Christopher A. Alabi

## Abstract

Despite an effective vaccine, measles virus (MeV) outbreaks persist in under-vaccinated communities, and no antiviral therapy is approved. MeV entry requires serial conformational changes in the fusion protein (F), a key antiviral target. We previously reported fusion inhibitory lipopeptides combining a fusion inhibitory peptide (FIP), which stabilizes prefusion F, with a heptad repeat C (HRC)-derived lipopeptide that binds the heptad repeat N (HRN) domain of triggered F; each component’s relative contribution to efficacy was unclear. Here, we dissect this interplay by synthesizing FIP lipopeptides with varying PEG linker lengths and comparing them to FIP-HRC conjugates. Longer linkers improved F binding, thermal stabilization, and antiviral potency. Heterodimeric lipopeptides that spatially separate FIP and HRC domains showed that both act independently yet compensatorily, achieving low nanomolar IC_50_ values and proteolytic stability. Toxicity of lipopeptides was minimal, independent of PEG linker length. These findings resolve the FIP-HRC synergy mechanism and offer a modular design framework applicable to other paramyxoviruses.

**Significance:** Measles remains a leading cause of vaccine-preventable death, and no antiviral therapies are currently approved. The viral fusion protein (F) drives membrane fusion through a conformational cascade that exposes discrete, chemically addressable states. Here we dissect the mechanistic interplay between two inhibitory molecules: a fusion inhibitory peptide (FIP) that stabilizes the prefusion state of MeV F, and a heptad repeat C (HRC) derived lipopeptide that traps the metastable extended intermediate of MeV F. By tuning the linker length and valency, and by spatially decoupling the two modules into heterodimers, we showed that FIP and HRC engage distinct conformational windows in an independent but compensatory manner. These results convert a mechanistic understanding of F activation into rationally engineered, protease-resistant antiviral lipopeptides.

**eTOC blurb:** Das, Handrejk, *et al.* resolved the mechanistic interplay between two fusion-inhibitor ligands carried on MeV targeting lipopeptides. Varying the linker length, valency, and spatial arrangement shows that the FIP and HRC modules act on distinct conformational states of MeV F independently but compensatory, yielding protease-resistant heterodimeric inhibitors with antiviral potency in the low nanomolar range and a generalizable framework for designing antiviral lipopeptides.

## Introduction

Despite the global availability of a safe and effective measles vaccine, measles virus (MeV) remains a significant public health concern. Outbreaks continue to occur in both low and middle-income (LMIC) and high-income countries and are mainly due to logistical barriers and vaccine hesitancy.^1–4^ Disruptions to routine immunization programs during the coronavirus disease 2019 (COVID-19) pandemic had a significant impact on population-level vaccine coverage, contributing to the resurgence of measles outbreaks worldwide.^5,6^ In addition to causing acute morbidity and mortality, MeV leads to immune suppression, weakening pre-existing immune memory, thereby increasing susceptibility to secondary infections.^7,8^ While vaccination is the cornerstone of measles prevention, the absence of an approved antiviral therapy leaves a gap in outbreak control and treatment of people at risk of developing the most severe measles sequela, such as immunocompromised and children below the age eligible for vaccination. The MeV fusion protein (F), a class I viral fusion protein that mediates fusion of viral and host membranes, is a target for antiviral development. Following the interaction of the MeV attachment protein (hemagglutinin, H) with the host cell receptors, MeV F undergoes highly regulated conformational rearrangements. In its native form, MeV F is maintained in a metastable prefusion state. Upon triggering, it transitions through a short-lived and metastable extended intermediate driven by exposed hydrophobic fusion peptides. This intermediate progresses to a ‘hemi-fusion’ stage, culminating in membrane pore formation and genome release, with MeV F in a highly stable post-fusion state (**Figure 1A**). Inhibiting this process at the level of conformational activation (i.e. at the prefusion stage) can prevent infection at the earliest step of the viral life cycle.^9–14^ The transient nature of the intermediate states, particularly the extended intermediate, presents key opportunities for therapeutic intervention.

**Figure 1.**
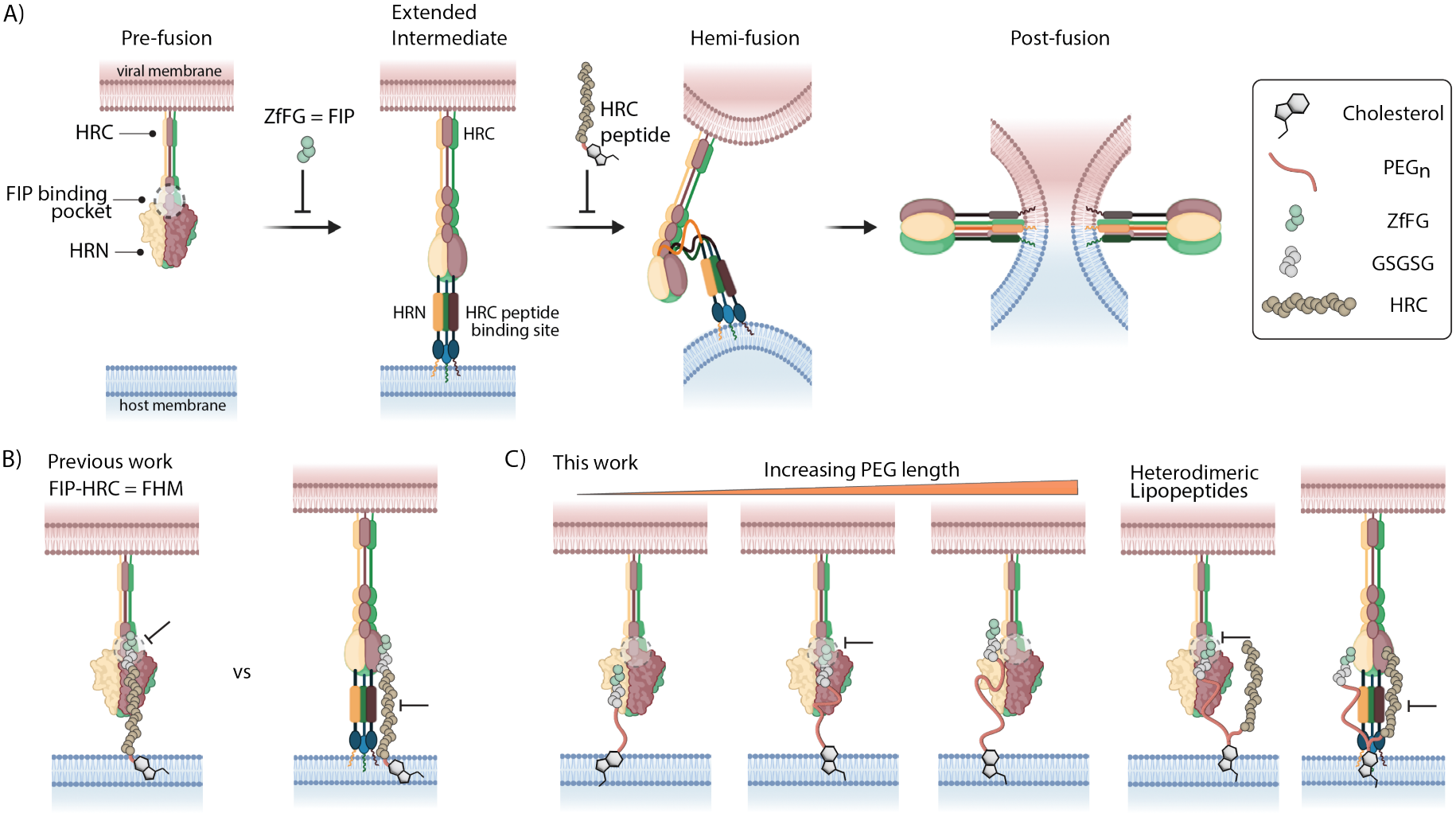
Strategies for inhibiting MeV fusion. (A) Fusion pathway of MeV F. This pathway can be inhibited at two stages by different ligands: Fusion Inhibitory peptides (FIP, ZfFG) in the first step prevent the transition from the prefusion state to the extended intermediate, while HRC-lipopeptides (second step) inhibit the progression from the extended intermediate to the hemi-fusion and post-fusion states. (B) Locations of inhibition by FIP and HRC-lipopeptides. (C) Influence of linker length (PEG_n_) and architecture on the accessibility of FIP to its binding site on the prefusion F and engagement of heptad repeat N (HRN) at the extended intermediate state with heterodimeric constructs. The host cell side is depicted, but the lipopeptide could also dock on the viral membrane.

Two promising strategies for inhibiting MeV fusion are depicted in **Figures 1A** and **1B**. The first approach involves using a short three amino acid [Cbz–(D-Phe)–(L-Phe)–Gly, ZfFG] fusion inhibitory peptide (FIP) that binds to MeV F in its prefusion conformation, thereby preventing the conformational changes that initiate membrane fusion (**Figure 1A** and **1B**). By stabilizing the prefusion state, FIP blocks the exposure and insertion of the fusion peptide into the host membrane (**Figure 1A**).^15,16^ Targeting MeV F with FIP is particularly attractive because it interferes with the earliest activation step, which could provide prophylactic benefits if administered prior to viral entry. The second strategy targets the extended intermediate conformation using peptides derived from the heptad repeat C (HRC) domain of F (**Figure 1A** and **1B**). These peptides bind the heptad repeat N (HRN) domain in the intermediate structure, preventing the refolding required for 6-helix bundle (6-HB) formation and subsequent membrane fusion.^17^ This approach effectively “traps” F in a non-productive conformation, halting the fusion process before membrane fusion occurs. This method, employed against multiple paramyxoviruses^11–14,18,19^ and recently against SARS-CoV-2,^20^ is a promising antiviral strategy. When conjugated with hydrophobic moieties such as cholesterol to improve membrane anchoring and half-life, rationally designed fusion-inhibitory lipopeptides exhibit potent antiviral potency both *in vitro* and *in vivo*.^19,21^

The different mechanisms of FIP and HRC highlight the importance of temporal and structural specificity in targeting F. The complementary nature of these approaches suggests a potential for combination therapies. A previous study explored this by engineering various lipopeptide inhibitors that interact with different functional domains of MeV F.^21^ Among these were an HRC-lipopeptide and a FIP lipopeptide, which demonstrated synergistic inhibition that exceeded the expected effects of the individual inhibitors. This unexpected synergy suggested a level of mechanistic coordination or compensation, raising the question whether the engagement of FIP and HRC-lipopeptides are spatiotemporally coupled or rather independent events.

A key structural consideration in the FIP-HRC lipopeptide is the role of the linker connecting FIP to the cholesterol anchor. Specifically, the spatiotemporal function of the HRC peptide remains unclear. It may serve as an inhibitory domain that binds to the HRN domain, potentially blocking its activity. Alternatively, the HRC peptide might act as a flexible spacer, allowing FIP to access its binding pocket on F. Another possibility is that it serves as an allosteric binder, enhancing the interaction between the FIP and the prefusion form of F by binding to specific residues. To further explore the mechanism of action, this study integrates lipopeptide synthesis, biochemical assays, competitive binding assays, and viral infection inhibition experiments to dissect the stage-specificity and mode of inhibitor action.

## Results

### Synthesis and characterization of FIP-PEG lipopeptides

To investigate whether the HRC-lipopeptide functions as a flexible spacer that facilitates FIP access to its binding pocket on the prefusion F, or as a separate inhibitory domain that binds to the HRN domain, we designed FIP lipopeptides with varying PEG linker lengths (PEG_n_). As depicted in **Figure 1C**, we hypothesized that optimizing PEG_n_ improves the spatial positioning of FIP and accessibility to distal binding sites, allowing it to more closely resemble the dimensions of previously reported FIP-HRC lipopeptide.^21^ We synthesized six monomeric and six homodimeric lipopeptides (see **Scheme S1** and **S2**), designated M_n_ and D_n_ where “n” represents the repeat of PEG (**Figure 2A** and **2B**). A flexible GSGSG linker was inserted between FIP and PEG to enhance accessibility to the binding site. **Figures 2A** and **2B** also depict previously synthesized constructs: the FIP-HRC-Cholesterol monomer (FHM), the FIP-HRC-Cholesterol homodimer (FHD), and the HRC-Cholesterol homodimer (HD).^21^ Synthesis of the FIP-PEG-Cholesterol lipopeptides began with the preparation of FIP-GSGSG-(PEG)n-cysteine using a CEM^@^ liberty blue peptide synthesizer. After purification, the C-terminal cysteine on each peptide was conjugated to either a Cholesterol-PEG_4_-maleimide monomer or dimer, followed by further purification via preparative HPLC and lyophilization. All compounds were validated using MALDI-TOF mass spectrometry (**Figure S1** and **S2**). Increasing PEG_n_ of both monomeric and homodimeric peptides resulted in earlier retention times during elution, indicating enhanced hydrophilicity (**Figure 2C** and **2D**). This effect is likely attributable to the dilution of the hydrophobic FIP peptide by the hydrophilic PEG units. The dimers showed greater hydrophilicity relative to the monomers (**Figure 2D**). To ensure that observed potency differences reflect differences in target engagement rather than lipopeptide self-assembly, we measured particle size by dynamic light scattering (DLS) across the concentration range used in the biological assays. FIP-PEG lipopeptides did not form significant particles under these conditions (**Figure S3**), supporting that the antiviral and binding differences described below reflect specific molecular interactions rather than aggregation effects.

**Figure 2.**
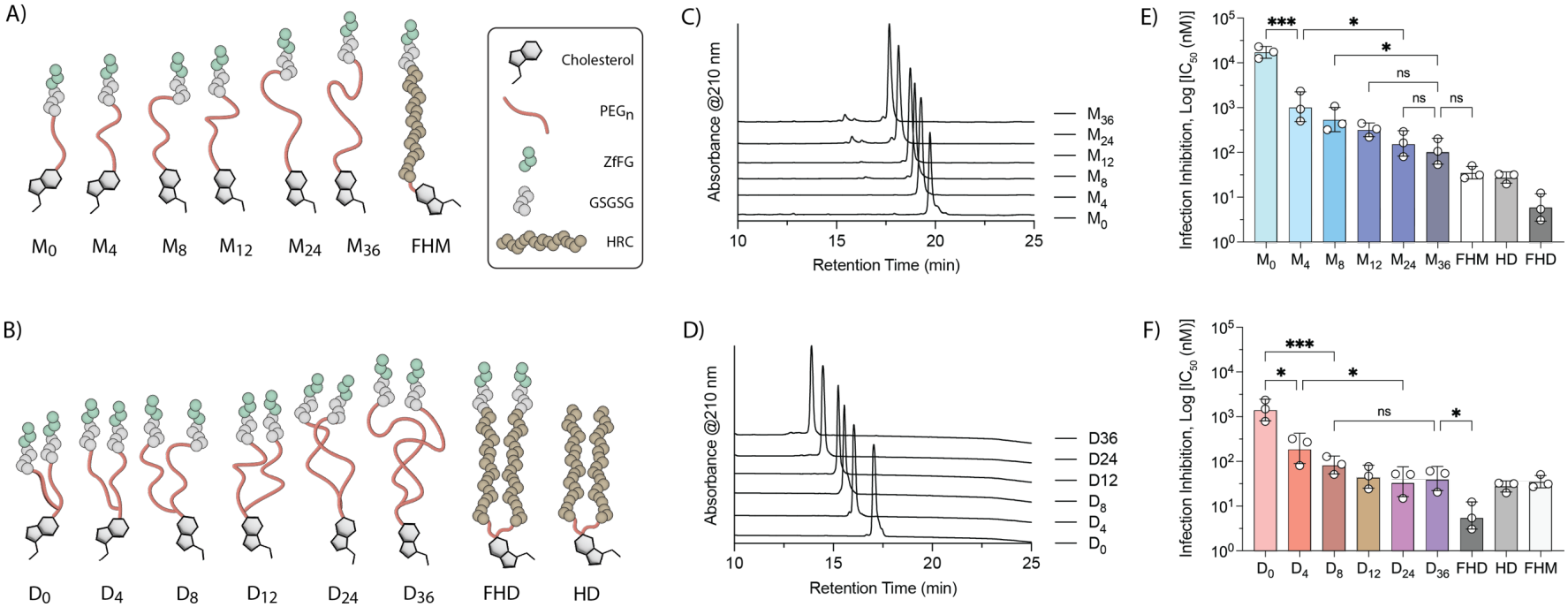
Antiviral potency of monomeric and homodimeric lipopeptides with different PEG_n_. Schematic representations of (A) monomeric (M₀–M₃₆) and (B) homodimeric constructs (D₀–D₃₆), andrelevant controls (FHM, FHD, and HD). HPLC retention time analysis of (C) monomeric (M₀–M₃₆) and (D) homodimeric constructs (D₀–D₃₆). Infection inhibition assay for (E) monomeric (M₀–M₃₆) and (F) homodimeric constructs (D₀–D₃₆), along with relevant controls (HD, FHD, FHM). IC₅₀ values represent the concentration required to inhibit infection by 50%. Assays were performed 3 times in duplicate; symbols show the mean of assays. Statistical comparisons were performed using one-way ANOVA followed by Tukey’s post-hoc test for pairwise comparisons on log-transformed IC₅₀ values. Selected relevant comparisons are shown; all comparisons can be found in **Table S1**. Significance thresholds: *p < 0.05, **p < 0.01, ***p < 0.001, ****p < 0.0001, ns = not significant. FHM: FIP-HRC-Cholesterol monomer, FHD: FIP-HRC-Cholesterol homodimer, HD: HRC-Cholesterol homodimer.

### PEG linker optimization enhances the antiviral potency of FIP-PEG lipopeptides

To evaluate the antiviral efficacy of different constructs, the monomeric and homodimeric variants were assessed for their ability to inhibit MeV dissemination in an immortalized B lymphoblastic cell line (B-LCL). As antiviral treatment *in vivo* is most likely to be initiated after an initial infection has already been established, testing inhibition of viral dissemination provides the best mimic for translation. As shown in **Figure 2E** and **Figure S4A**, the antiviral potency of monomeric lipopeptides increased in a dose-dependent manner. Increasing the PEG_n_ of monomeric compounds resulted in increased potency in inhibiting infection, with M₂₄ (IC_50_ = 179±62 nM) and M₃₆ (IC_50_ = 121±43 nM) showing potencies approaching that of FHM (IC_50_ = 36±7 nM). These results demonstrate that increasing the PEG_n_ leads to a >100-fold reduction in IC₅₀ for M₃₆ relative to M₀ (IC_50_ = 17.7±3 µM), demonstrating the importance of PEG extension to binding site accessibility.

Dimerization of the constructs resulted in a substantial increase in antiviral potency compared to their monomeric counterparts (**Figure 2F**, **Figure S4B**). The difference in antiviral potency between dimers and monomers with the same PEG_n_ waned with increasing PEG_n_. Particularly, D₂₄ (IC_50_ = 40±12 nM) and D₃₆ (IC_50_ = 45±12 nM) exhibited the highest potency among the dimers, with IC_50_’s approaching that of FHD (IC_50_ = 7±3 nM) and mirroring FHM (**Figure 2F**). HD and D_36_ were statistically indistinguishable (**Figure 2F**), whereas FHD, which combines FIP and HRC, was more potent than either, suggesting that the dimeric geometry allows HRC to reach HRN while FIP is bound.

### Increased binding affinity of lipopeptides through linker length optimization

To study whether the enhanced antiviral potency of engineered FIP-PEG lipopeptide constructs is attributed to their F binding affinity, we performed a competitive binding assay utilizing a fluorescently labeled FIP (FIP-FL) as a probe in which we evaluated the ability of the lipopeptides to inhibit FIP-FL binding to MeV F. To allow for a stable interaction with F without capturing differences in diffusion and membrane insertion rate between constructs, we added lipopeptides before FIP-FL. The concentration required to displace 50% of the labeled FIP-FL probe, denoted as the IC_50_ value, was calculated to quantify the relative binding strength of each construct.

As shown in **Figure 3A** and **Figure S4C**, monomeric constructs demonstrated enhanced displacement of FIP-FL with increasing PEG_n_. Displacement by M₂₄ (IC_50_ = 976±120 nM) and M₃₆ (IC_50_ = 496±38 nM) was comparable to that of FHM (IC_50_ = 976±244 nM). Homodimeric constructs (**Figure 3B** and **Figure S4D**) exhibited greater binding displacement compared to their monomeric counterparts; notably, D_36_ (IC_50_ = 47±11 nM) displayed binding displacement that exceeded that of FHD (IC_50_ = 251±121 nM). HD (IC_50_ > 50 µM), with no FIP, showed minimal displacement of FIP-FL. These findings suggest that the increased potency observed for both monomeric and homodimeric FIP-PEG lipopeptides (**Figures 2E** and **2F**) can largely be attributed to improved target engagement of FIP with its cognate binding site on F. Toxicity of lipopeptides was minimal (Figure S4E and S4F). M₃₆ and FHD showed low level toxicity at their IC_50_. All other lipopeptides did not show any toxicity, or only at concentrations higher than their IC_50_.

**Figure 3.**
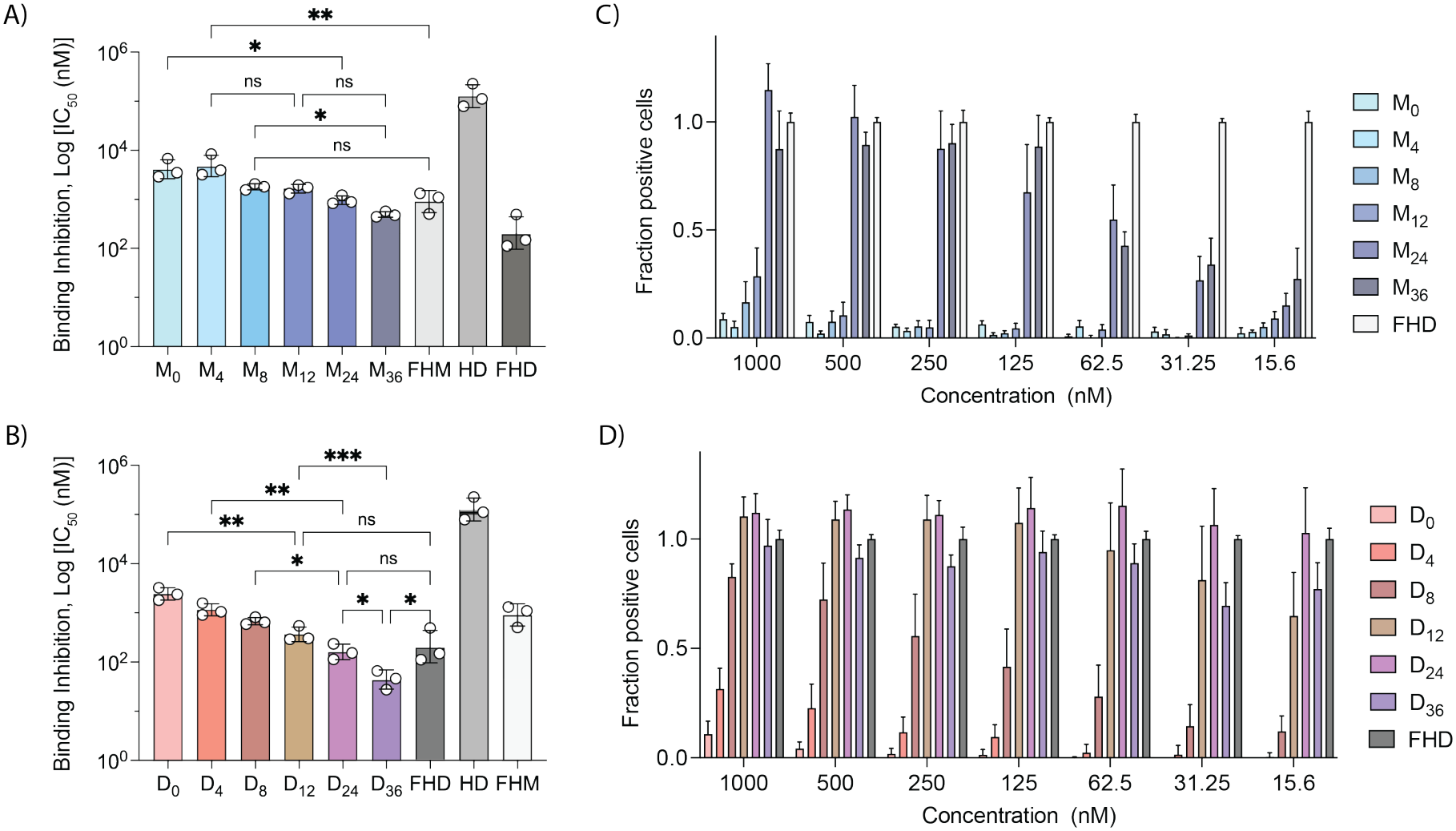
FIP-FL displacement by monomeric and homodimeric lipopeptides with different PEGn. (A) Monomeric (M₀–M₃₆) and (B) homodimeric constructs (D₀–D₃₆) with different PEGn were assessed, along with the relevant controls (FHM, HD, and FHD), for their ability to displace a fluorescently labeled FIP peptide (FIP-FL) bound to MeV F. IC₅₀ values represent the concentration required to inhibit 50% binding of FIP-FL. The assay was performed 3 times in duplicate; symbols show the mean of individual assays. Statistical comparisons were performed using one-way ANOVA followed by Tukey’s post-hoc test for pairwise comparisons on log-transformed IC50 values. Selected relevant comparisons are shown. All comparisons can be found in **Table S2**. Significance thresholds: *p < 0.05, **p < 0.01, ***p < 0.001, ****p < 0.0001, ns = not significant. (C, D) Thermal stabilization assay of (C) monomeric and (D) homodimeric constructs. HEK 293T cells expressing MeV F were incubated overnight at 37°C. The cells were then incubated at 4°C with the indicated compounds (x-axis) and then placed at 55°C for 30 minutes. The cells were stained at 4°C with pre-fusion conformation specific mouse mAb, and secondary anti-mouse antibodies conjugated with Alexa 488. Stained cells were identified using Cytation 5. The values on the y-axis indicate the fraction of positive cells compared to untreated cells, and represent the percentage of conformational antibody binding (reflecting the percentage of F in pre-fusion state). Data are shown as mean ± SEM from biological replicates (n = 3–6) and normalized to FHD. FHM: FIP-HRC-Cholesterol monomer, FHD: FIP-HRC-Cholesterol homodimer, HD: HRC-Cholesterol homodimer.

### Thermal stabilization of MeV F by monomeric and homodimeric constructs

Binding of FIP to its target site on MeV F in its prefusion conformation is expected to stabilize and prevent the transition to intermediate and post-fusion states.^21^ To evaluate the impact of FIP binding on the stability of F, we employed a thermal stabilization assay that evaluated the ability of various constructs to protect the target protein from temperature triggered conformational changes, a commonly used proxy for activation of F. A monoclonal antibody (77) was used to detect the prefusion conformation of MeV F.^22^

Increasing concentrations of the monomeric and homodimeric lipopeptides led to enhanced thermostability, indicated by a higher fraction of prefusion F positive cells (**Figure 3C** and **Figure 3D**). Consistent with previous observations, monomeric peptides with increased PEG_n_, M₂₄ and M₃₆, exhibited improved thermal stabilization of F in a dose-dependent manner. All homodimeric constructs displayed superior thermal stabilization compared to their monomeric counterparts (**Figure 3D**). The homodimeric compounds D₁₂ to D₃₆ demonstrated pronounced, dose-dependent stabilization of MeV F. Notably, D₂₄ achieved stabilization levels comparable to those of FHD, with both constructs providing complete protection of MeV F from thermal activation at the lowest tested concentration of 15.6 nM. While D₃₆ exhibited the highest binding affinity in the displacement assay (**Figure 3B**), D₂₄ conferred the greatest stabilization of F in the thermal stability assay **(Figure 3D)**.

### Heterodimeric constructs exhibit potent antiviral activity, thermal stabilization, and proteolytic stability

Data thus far indicate that relative to the FHM and FHD controls, the longer monomeric and homodimeric constructs exhibit comparable or enhanced target engagement, with similarity in F stabilization. However, their antiviral potency is two to three times lower than FHM and FHD. One plausible explanation for this discrepancy is that the HRC sequence binds to exposed HRN in the extended intermediate state of a subset of MeV F that evade the inhibitory effects of FIP.

To further explore this HRC-HRN pathway, we developed heterodimers (HTD) that, unlike FHM and FHD, chemically separate the FIP binding module from the HRC binding module (**Figure 4A**). This functional decoupling allows for the independent optimization of PEG_n_ for target engagement of FIP, while introducing the HRC on a separate arm to facilitate HRC-HRN interactions in cases where the FIP mechanism is either bypassed or inactive. These HTD maintain stoichiometry comparable to FHM for both FIP and HRC. To create these HTD constructs, we employed a modular two-step conjugation approach (**Scheme S3**). In the first step, the HRC peptide was conjugated to one arm of a bifunctional cholesterol-modified PEG linker, [Mal-PEG₄]₂-Chol, yielding a mono-substituted intermediate that was subsequently purified. In the second step, the FIP-PEG_n_ peptide, modified with a cysteine at the C-terminus, was introduced to the second free maleimide moiety of the intermediate under similar reaction conditions. The final product, designated HTD_n_ (where n = 12, 24, or 36 PEG), was successfully isolated and validated via MALDI-MS (**Figure S5**). Notably, unlike the monomeric and homodimeric lipopeptides, the retention times for all three HTD constructs were similar (**Figure 4B**), likely due to the comparable PEG lengths and the significant influence of the HRC arm on the overall hydrophobic characteristics of the constructs. We evaluated heterodimeric constructs (HTD₁₂, HTD₂₄, HTD₃₆) for their ability to inhibit viral infection and stabilize the MeV F. All HTD constructs exhibited potent binding and infection inhibition in a dose-dependent manner (**Figure S6**), with IC₅₀ values consistently in the 10-25 nM range for HTD₁₂ (IC_50_ = 22±2 nM), HTD₂₄ (IC_50_ = 16±2 nM), and HTD₃₆ (IC_50_ = 19±2 nM) (**Figure 4C** and **S6A**). Notably, these IC₅₀ values were slightly lower than those of the FHM construct (IC_50_ = 36±7 nM), and HD (IC_50_ = 28±4 nM), supporting our earlier hypothesis that the HRC sequence binds to exposed HRNs in the extended intermediate state of F that evaded the inhibitory effects of FIP.

**Figure 4.**
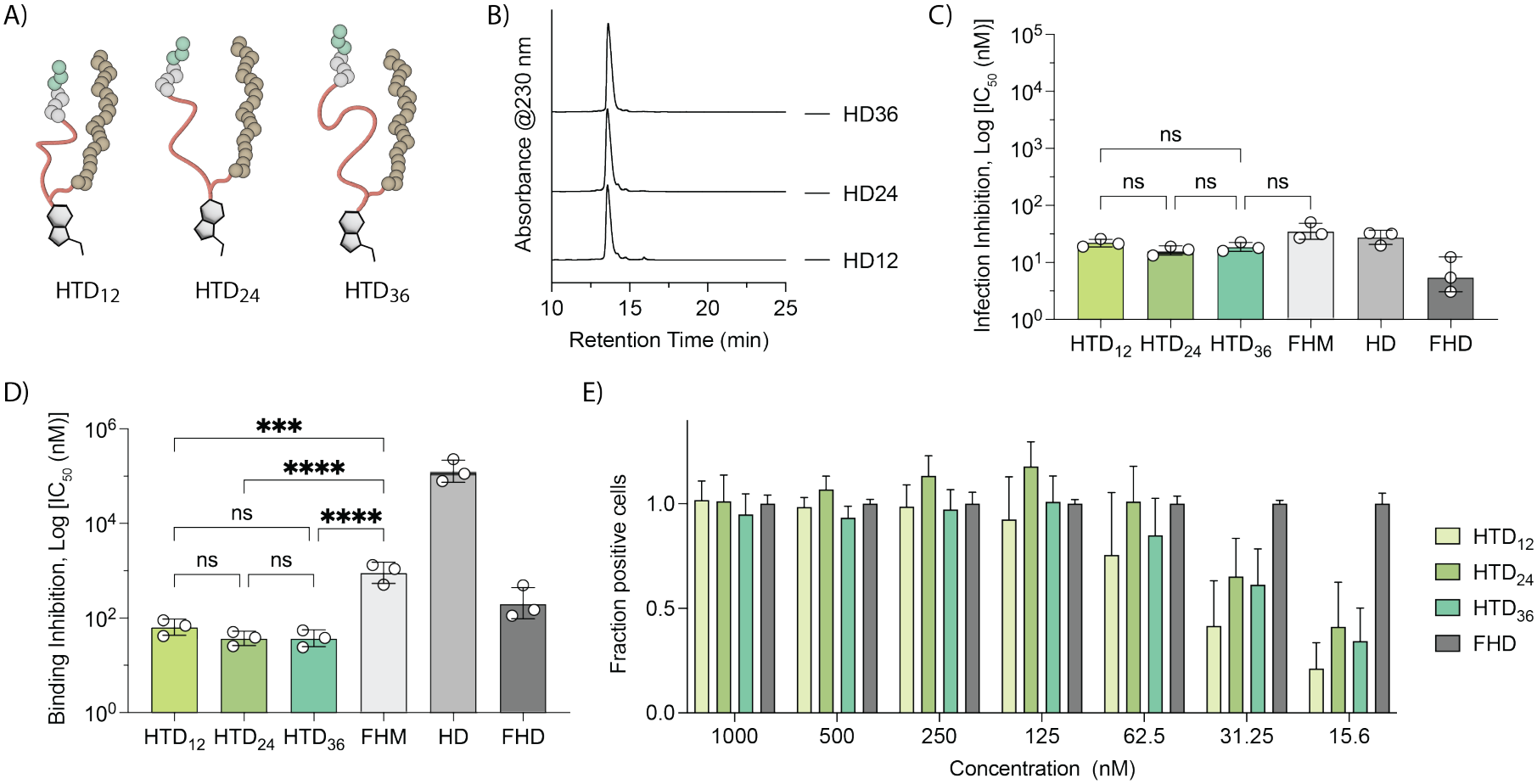
Antiviral potency and FIP-FL displacement by heterodimeric constructs with different PEG_n_. (A) Schematic of heterodimeric constructs (HTD₁₂, HTD₂₄, HTD₃₆) with different PEG_n_. (B) HPLC retention time analysis of heterodimeric constructs. (C) Infection inhibition assay for HTD constructs along with relevant controls (HD, FHD, FHM). Quantified IC₅₀ values represent the concentration required to inhibit 50% infection. (D) HTD constructs were assessed for their ability to inhibit binding of a FIP-FL bound to the MeV F. IC₅₀ values indicate concentration required to inhibit 50% binding of FIP-FL. The assays were performed three times in duplicate; symbols show the average value of individual assays. Statistical comparisons were performed using one-way ANOVA followed by Tukey’s post-hoc test for pairwise comparisons on log-transformed IC₅₀ values. Selected relevant comparisons are shown. All comparisons can be found in **Table S3**. Significance thresholds: *p < 0.05, **p < 0.01, ***p < 0.001, ****p < 0.0001, ns = not significant. (E) Thermal stabilization assay of HTD constructs. Fraction of positive cells was defined based on detection of the FIP-stabilized F on the cell surface after incubation at 55°C. Data are shown as mean ± SEM from biological replicates (n = 3–6) and normalized to FHD. FHM: FIP- HRC-Cholesterol monomer, FHD: FIP-HRC-Cholesterol homodimer, HD: HRC-Cholesterol homodimer.

To demonstrate that the HRC arm was indeed engaging specifically to the MeV HRN sequence, we also created HTDs using a mismatched peptide sequence (VIKI HRC, derived from human parainfluenza 3, HPIV3). HTDs containing the mismatched VIKI HRC peptide exhibited markedly reduced potency (**Figure S7A**) while their ability to engage F, determined via the competitive binding assay, remained comparable (**Figure S7B**).

FHD displayed slightly higher antiviral efficacy compared to HTDs, which can be attributed to the avidity effect given the presence of two FIP moieties per FHD, a feature that is not present in the HTD constructs. The HTD constructs demonstrated significantly improved FIP-FL displacement compared to FHM (**Figure 4D** and **Figure S6B**) indicating improved target engagement with the HTD scaffold. As expected, all HTD constructs outperformed the HD construct, which lacks FIP. Thermal stabilization profiles (**Figure 4E**) provided further evidence of the HTD effectiveness, revealing strong dose-dependent stabilization of MeV F. Notably, maximum F stabilization was achieved at HTD concentrations as low as 62.5 nM (**Figure 4E**), again suggesting strong target engagement via the FIP moiety on the HTDs. All heterodimeric lipopeptides did not show toxicity at their respective IC_50_, and minimal toxicity at 2000nM or above (Figure S6C and S7C).

To further validate the hypothesis that the FIP and HRC moieties function independently and exhibit distinct spatiotemporal characteristics, we investigated whether the antiviral activities of FHM could be reconstituted by simply mixing a FIP-PEG lipopeptide with an HRC lipopeptide. This is particularly relevant since the FIP-PEG lipopeptide and HRC lipopeptide constructs target different stages of the MeV fusion process. The antiviral potency of the 1:1 mixture of M_24_ and the HRC lipopeptide (HM) (IC_50_ = 27±3 nM) closely resembled that of FHM (IC_50_ = 35±4 nM) and HTD_24_ (IC_50_ 16±2 nM) (**Figure S8A**). M_24_ alone (IC_50_ 445±53 nM) was less potent than HM alone (IC_50_ 19±2 nM) or the combination of both. Additionally, the binding competition data (**Figure S8B**) confirmed that the 1:1 mixture of FIP-PEG lipopeptide and HRC lipopeptide exhibited improved binding, with a competitive binding IC_50_ of approximately 630±140 nM, compared to the HD.

Proteolytic stability of the HTD constructs was evaluated by ELISA using a β-cyclodextrin-coated immunoassay plate, wherein cholesterol conjugation on each construct enables adherence to the plate through β-CD/cholesterol complexation. However, coating efficiency was strongly dependent on construct composition; more hydrophilic constructs, particularly M_24_ and D_24_, exhibited substantially reduced binding to the PolySorb plate relative to FHD and FHM, whereas HTD_24_ displayed intermediate coating capacity (**Figure S9A**). This differential adhesion likely reflects variable accessibility of the cholesterol moiety to the immobilized β-CD, with increased PEGylation and hydrophilicity reducing plate interactions. Following incubation with Proteinase K (PK), residual F binding capacity was assessed as a functional readout of construct integrity (**Figure S9B**). FHD showed a marked loss of binding after PK treatment, retaining only about 10% of the PBS-treated signal. FHM, M_24_, and HTD_24_, despite their differing architectures, each retained a substantial fraction of binding activity after PK treatment, roughly 50 to 60% of PBS-treated signal, with overlapping variability among the three constructs. Together, these results indicate that HTD_24_ retained F binding activity following protease exposure at a level comparable to FHM and M_24_, whereas FHD activity was largely abolished.

## Discussion

Paramyxovirus F proteins share a conserved, ordered activation pathway, and this conservation has allowed lipid or cholesterol-conjugated HRC-derived peptides to achieve potent antiviral activity in vitro and in vivo against viruses such as HPIV3 and Nipah.^23–30^ These HRC-based inhibitors, however, target only the intermediate state of F. Combining an HRC peptide with a prefusion-directed FIP on a single membrane-anchored scaffold creates two mechanistically distinct points of intervention, but how the two components cooperate has remained unresolved.^21^

Our results address this question: FIP and HRC act independently on two distinct, sequential conformational states of MeV F. FIP stabilizes the prefusion state, while HRC traps the extended intermediate that forms in virus escaping FIP inhibition. This independence means the two components do not need to be structurally linked to act together: spatially separated heterodimers, and even simple mixtures of the two components, achieve potency comparable to the original FIP-HRC conjugates. This both resolves the synergy previously observed for FIP-HRC lipopeptides and offers a modular principle for designing future inhibitors. We arrived at this result by concentrating our studies on the linker that connects FIP to the cholesterol anchor. We hypothesized that the HRC linker could either (1) function as an inhibitory domain that binds to the HRN domain, (2) serve as a flexible spacer facilitating FIP’s access to its binding site on F, or (3) act as an allosteric modulator that enhances the interaction between FIP and the prefusion conformer of F. To explore these hypotheses, we synthesized a series of constructs, including monomeric, homodimeric, and heterodimeric forms of the FIP lipopeptide using PEG spacers of varying lengths, and assessed their antiviral efficacy, relative binding affinity for the FIP pocket, and ability to stabilize F in its prefusion state. Our findings reveal nuanced interactions whereby the structural characteristics of these lipopeptides critically influence their binding affinity, antiviral potency and mechanisms of action on MeV F.

In previous studies, linker length has been shown to influence the antiviral potency of lipopeptides against SARS-CoV-2 and SARS-CoV pseudoviruses.^25^ Here, we show that the linker length and avidity of the FIP lipopeptide play essential roles in modulating the binding and functional interaction of FIP with MeV F. Increasing the PEG_n_ leads to improved FIP binding and stabilization of MeV F in its prefusion state, leading to improved antiviral potency, while maintaining minimal toxicity. FIP, tethered close to the membrane-anchoring cholesterol by a short linker, has limited conformational access to its binding pocket on F, which may sit at some distance from the membrane interface. Extending the PEG spacer increases the effective reach and conformational freedom of the tethered FIP, increasing the frequency and stability of productive engagement with its binding pocket. Furthermore, homodimeric constructs significantly enhanced antiviral potency compared to their monomeric counterparts, suggesting that multivalency and spatial arrangement are crucial for effective inhibition. IC_50_ values are determined per total construct, and are not normalized per FIP or HRC group. This means that dimeric constructs inherently present twice the FIP content compared to monomeric construct. Importantly, we show that potency of dimeric constructs is up to 5-fold higher compared to monomeric constructs, indicating the contribution of avidity beyond the predicted effect from doubling the amount of FIP molecules. The ability to regulate FIP lipopeptide potency by engineering accessibility and valency underscores the importance of structural integrity in lipopeptide design.

Our investigation into the impact of the HRC sequence through the development of heterodimeric lipopeptide constructs highlights the distinct roles that the FIP and HRC domains play in modulating antiviral potency. While the longer monomeric and homodimeric constructs demonstrated comparable target engagement and stabilization of MeV F relative to the controls (FHM and FHD), their potency was 2-3 fold lower, suggesting that the HRC sequence may bind to exposed HRNs in the extended intermediate state of F that evade FIP inhibition. To further delineate these interactions, the HTDs were designed to spatially separate the FIP and HRC binding modules, allowing for independent optimization and enhancing the likelihood of HRC engaging with HRNs independently of FIP. The successful synthesis of these constructs, as validated by MALDI-MS, underscores the potential for leveraging chemical design to improve therapeutic engagement and efficacy.

The antiviral efficacy of HTD constructs was promising, with IC₅₀ values in the low nanomolar range and surpassing those of FHM and HD, supporting our hypothesis that FIP and HRC act independently yet compensate for one another: FIP inhibition alone can block infection, but virus that escapes this pathway is rescued by HRC trapping MeV F at the extended intermediate state. Notably, the results from mixed lipopeptide assays corroborated the independent but compensatory action of the two domains, as their 1:1 combination closely matched the potency of the HTD constructs. FHD showed a pronounced loss of MeV F binding after Proteinase K treatment, retaining only about 10% of PBS-treated signal. FHM, M_24_, and HTD_24_ each retained roughly half or more of their activity, with substantial overlap among the three and no clear separation between them. This indicates that proteolytic susceptibility differs between the FHD homodimer and the other constructs, though the present data do not distinguish which structural feature, spatial separation of FIP and HRC, dimerization, or linker composition, accounts for this difference. Nonetheless, HTDs with spatially separated FIP and HRC binding modules retain FIP potency despite proteolytic conditions that digest the HRC domain and render FHD inactive. Overall, these findings present a robust framework for understanding the interplay between FIP and HRC moieties and paves the way for enhanced antiviral therapeutic strategies targeting viral fusion processes.

In summary, our findings show that FIP and HRC engage distinct, sequential conformational states of F and inhibit MeV fusion independently, yet each compensates for the other to block viral entry. Because the two ligands do not require direct structural coupling, heterodimeric lipopeptides allow each to be optimized separately, combining complementary antiviral strategies while improving proteolytic stability beyond that of the original FIP-HRC conjugates. These findings establish a mechanistic and modular framework for engineering antiviral lipopeptides against MeV and, potentially, other paramyxoviruses with a conserved fusion activation pathway, supporting their continued development as a much-needed antiviral therapy for measles.

## Methods

### RESOURCE AVAILABILITY

Lead contact: Further information and requests for resources and reagents should be directed to and will be fulfilled by the lead contact, Christopher A. Alabi.

Materials availability: Protocols for the generation of peptides, lipopeptides, and intermediates will be made available on request.

Data and code availability: All data reported in this paper will be shared by the lead contact upon request. Any additional information required to re-analyse the reported data is available from the lead contact upon request.

### EXPERIMENTAL MODEL AND SUBJECT DETAILS

#### Cell lines and viruses

The human Epstein-Barr virus-transformed (EBV) B-lymphoblastic cell line (B-LCL) and the human melanoma cell line Mel-JuSo transfected with the Edmonston MeV-Fusion protein (Mel-JuSo MeV F)^31^ were maintained in RPMI-1640 medium (Lonza) supplemented with penicillin (10^5^ U/l), streptomycin (100mg/l), 2mM L-glutamine and 10% fetal bovine serum (FBS; Life Technologies, ThermoFisher Sceintific) at 37°C in 5% CO2. HEK293T cells were grown in Dulbecco’s modified Eagle’s medium (DMEM; Life Technologies; Thermo Fisher Scientific) supplemented with 10% FBS) supplemented with penicillin (10^5^ U/l), streptomycin (100mg/l) and 2mM L-glutamine at 37°C in 5% CO2. The recombinant Measles Virus (MeV) expressing the reporter protein Venus at position three of the genome rMeV^KS^Venus(3) is based on a clinical isolate from Khartoum, Sudan,^32^ and was grown in B-LCL.

### METHOD DETAILS

#### Peptide synthesis and purification

All amino acids were purchased from Sigma-Aldrich (St. Louis, MO). Solvents (Dimethylformamide (DMF), Dimethylsulfoxide (DMSO), Tetrahydrofuran (THF), Acetonitrile (ACN), and *N,N*-diisopropylethylamine (DIPEA)) were purchased from Fisher Chemical (Waltham, MA). *N,N*′-diisopropylcarbodiimide was procured from Oakwood Products Inc (Estill, SC). Oxyma Pure, Piperidine, Triisopropylsilane (TIS), and 3,6-dioxa-1,8-octanedithiol (DODT) were purchased from Sigma-Aldrich (St. Louis, MO). The MV HRC and FIP-MV HRC peptides (MeV HRC_450-485_ and FIP-MeV HRC_450-485_) were purchased as purified and lyophilized solid powders from CPC Scientific (Sunnyvale, CA).

MeV HRC_450-485_: *Ac*-PPISLERLDVGTNLGNAIAKLEDAKELLESSDQILRGSGSGC FIP: Z-fFG-GSGSGC (Z = Cbz protecting group; f = D-Phenyl alanine)

All the PEGylated peptides (FIP-PEG_n_-C; Sequence: Z-fFG-GSGSG-PEG_n_-C-CONH_2_, where n = 0, 4, 8, 12, 24, and 36, respectively) were terminated with a C-terminal Cys residue for cholesterol conjugation using thiol-maleimide chemistry. All peptides were synthesized on Rink Amide MBHA LL resin using 9-fluorenylmethoxycarbonyl (Fmoc) chemistry in a microwave-assisted automated peptide synthesizer (CEM Liberty Blue). The peptides were subsequently cleaved from the resin using a cleavage cocktail containing Trifluoroacetic acid (TFA), TIS, water, phenol, and DODT in the ratio of 90:2.5:2.5:2.5:2.5, for 4 h. TFA was then evaporated using nitrogen and the solution volume was concentrated to ∼10-15% of the original volume. The peptides were then precipitated using ice-cold ether. The crude peptide was dissolved in DMF and purified on the reverse-phase preparative HPLC (RP-HPLC). The purification was performed using a Phenomenex Jupiter C4 LC column 300Å (150 x 21.2 mm, particle size 5 μm) using the following solvents as the mobile phases: (A) water with 0.1% TFA and (B) acetonitrile (ACN) with 0.1% trifluoroacetic acid. The following linear gradient at a flow rate of 20 mL/min was used: 5-80% (B) over the first 20 min, followed by 80-100% (B) in the next 3 min, and then a wash step at 100% (B) for 3 min. The column was returned to 5% ACN in 4 min, and equilibrated at 5% min ACN over the last 5 min. The desired peaks were collected, characterized using MALDI-TOF mass spectroscopy and lyophilized to dryness to obtain pure peptides.

#### Lipopeptide conjugation (monomers, dimers, and heterodimers)

##### (FIP-PEG_n_-C)-PEG_4_-Chol monomers

The PEGylated peptide FIP-PEG_n_-C, dissolved in DMSO, was added to Mal-PEG_4_-Chol (1 equivalent) in THF, followed by DIPEA (10 equivalents), and the mixture was stirred overnight at room temperature (**Scheme S1**). The product was purified by RP-HPLC on a Phenomenex Jupiter C4 column (300 Å, 150 x 21.2 mm, 5 μm particle size), using water with 0.1% TFA (mobile phase A) and ACN with 0.1%

TFA (mobile phase B) at a flow rate of 20 mL/min: 30 to 80% B over 20 min, 80 to 100% B over 3 min, a 3 min hold at 100% B, return to 30% B over 4 min, and a 5 min equilibration (35 min total run time). Fractions were collected, confirmed by MALDI-TOF mass spectrometry (**Figure S1**), and lyophilized to give (FIP-PEG_n_-C)-PEG_4_-Chol as a white fluffy powder.

##### [(FIP-PEG_n_-C)-PEG_4_]_2_-Chol)

The PEGylated peptide FIP-PEG_n_-C, dissolved in DMSO, was added to [Mal-PEG_4_]_2_-Chol (0.5 equivalents) in THF, followed by DIPEA (10 equivalents), and the mixture was stirred overnight at room temperature (**Scheme S2**). The product was purified by RP-HPLC on a Phenomenex Jupiter C4 column (300 Å, 150 x 21.2 mm, 5 μm particle size), using water with 0.1% TFA (mobile phase A) and ACN with 0.1% TFA (mobile phase B) at a flow rate of 20 mL/min: 30 to 80% B over 20 min, 80 to 100% B over 3 min, a 3 min hold at 100% B, return to 30% B over 4 min, and a 5 min equilibration (35 min total run time). Fractions were collected, confirmed by MALDI-TOF mass spectrometry (**Figure S2**), and lyophilized to give [(FIP-PEG_n_-C)-PEG_4_]_2_-Chol as a white powder.

##### ([(FIP-PEG_n_)_1_| (MeV HRC)_1_-PEG_4_]-Chol)

MeV HRC_450-485_ was conjugated to the [Mal-PEG_4_]_2_-Chol linker in two steps (**Scheme S3**), both purified by RP-HPLC on a Phenomenex Jupiter C4 column (300 Å, 150 x 21.2 mm, 5 μm particle size) using water with 0.1% TFA (mobile phase A) and ACN with 0.1% TFA (mobile phase B) at a flow rate of 20 mL/min, with a gradient of 30 to 80% B over 20 min, 80 to 100% B over 3 min, a 3 min hold at 100% B, return to 30% B over 4 min, and a 5 min equilibration (35 min total run time).

In Step 1, MeV HRC_450-485_, dissolved in DMSO, was added to [Mal-PEG_4_]_2_-Chol (4 equivalents) in THF, followed by DIPEA (5 equivalents), and the mixture was stirred at room temperature for 3 h. Fractions were collected, confirmed by MALDI-TOF mass spectrometry, and lyophilized to give [(MeV HRC_450-485_-PEG_4_), (Mal-PEG_4_)]-Chol as a white powder.

In Step 2, FIP-PEG_n_-Cys (1 equivalent), dissolved in DMSO, was added to [(MeV HRC_450-485_-PEG_4_), (Mal-PEG_4_)]-Chol from step 1 dissolved in a 1:1 mixture of DMSO and THF, followed by DIPEA (10 equivalents), and the mixture was stirred at room temperature for 5 h. Fractions were collected, confirmed by MALDI-TOF mass spectrometry (**Figure S3**), and lyophilized to give [(FIP-PEG_n_)_1_|(MeV HRC)_1_-PEG_4_]-Chol as a white fluffy powder.

#### Infection inhibition assay

The potency of lipopeptides was evaluated using a previously established MeV dissemination assay^33^ (**Scheme S4**). Briefly, 150 B-LCL infected with rMeV^KS^Venus(3) were co-cultured with 60.000 uninfected B-LCL per well in round-bottom 96-well plates in RPMI-1640 medium supplemented with penicillin (10^5^ U/l), streptomycin (100mg/l), 2mM L-glutamine and 10% fetal bovine serum at 37°C in 5% CO2. Lipopeptides were added to the co-cultures simultaneously in 5-fold dilutions starting at 10 µM. MeV dissemination was analyzed 48 h post co-culture using flow cytometry (BD FACS Lyric). Infection percentage was determined by measuring venus^+^ events. Lipopeptides were tested in duplicate in three independent assays. IC_50_ values throughout the manuscript are reported as total construct (molecule) concentration and are not normalized per FIP or HRC group.

#### Competitive displacement assay

Mel-JuSo MeV F cells were incubated with lipopeptides in 5-fold dilutions starting at 50 µM for 30 min at 37°C. The fluorescently labeled FIP-Fluorescein was added at 10 µM to the cells and incubated for 1 hour at 37°C. Cells were washed with PBS supplemented with 0.05% bovine serum albumin and 2 mM EDTA and fixed using 4% paraformaldehyde (PFA). The binding displacement of FIP-Fluorescein by lipopeptides was determined by flow cytometry by measuring Fluorescein^+^ events. Lipopeptides were tested in duplicates in three independent experiments. IC_50_ values throughout the manuscript are reported as total construct (molecule) concentration and are not normalized per FIP or HRC group.

#### Cytotoxicity assay

Cytotoxicity on BLCL was evaluated by lactate dehydrogenase (LDH) measurement. Uninfected BLCL were incubated with lipopeptide for 48 hours. 50 µl supernatant of each well was used to measure tissue damage (CytoTox 96® Non-Radioactive Cytotoxicity Assay, Promega) according to the manufacturers protocol. Data is normalized to untreated controls (set to 0%) and lysis controls (set to 100%).

#### Thermal stabilization assay

HEK293T cells were transiently transfected with a plasmid encoding MeV F protein strain B3 (GS3325-1) using lipofectamine^TM^ 2000 (ThermoFisher). 24 h post-transfection, cells were incubated with the respective lipopeptides shown in the figures (1,000 nM, 2-fold dilutions) for 30 min at 4 °C, then for 30 min at 55 °C (**Scheme 5**). Cells were washed with CO₂-independent medium (Gibco™) and incubated for 1 h at 4°C with a primary antibody that binds the prefusion F and arrests the intermediate state of MeV F (77; 50nM).^22^ Cells were washed and incubated with goat anti-mouse Alexa Fluor 488 secondary antibody (1:500, ThermoFisher). Finally, cells were washed before fixation with 4% PFA and nuclear staining with 4′,6-diamidino-2-phenylindole (DAPI; ThermoFisher). Plates were imaged with a Cytation5 (Agilent BioTek), and the relative fluorescence of antibody-bound cells was determined using BioTek Gen5 software.

#### Proteolytic stability assay

A white 96-well PolySorb immunoassay plate was coated with 100 μL of FIP-cholesterol conjugates at 2 μg/mL in 0.05 M NaCO_3_ buffer (pH 9.6) overnight at 4°C. The plate was washed three times with 200 μL of PBST (1X PBS and 0.1% Tween) per well and blocked with 200 μL of 1X PBS containing 3% milk per well overnight at 4°C. The plate was washed three times with 200 μL of PBST per well. To prepare protease treatments, Proteinase K (ThermoFisher, EO0491) was first diluted to 10 μg/mL in 1X PBS and then incubated with DMSO or 10 μM of MSACK (Cayman Chemical, 42456; diluted from 10 mM stock solution in DMSO) for 30 minutes at 37°C. Proteinase K solutions were then added to samples and incubated for 1 hour at 37°C. The plate was then washed three times with 200 μL of PBST per well and then incubated with Fecto2M (MeV F)^34^ diluted to 10 nM in 50 μL PBST+1% milk. The plate was slowly mixed for 1 hour at room temperature. The plate was washed three times with 200 μL of PBST per well and then incubated with Streptactin conjugated to horsereadish peroxidase (HRP) diluted 1:10,000 in 50 μL PBST+1% milk. The plate was slowly mixed for 1 hour at room temperature. The plate was then washed three times with 200 μL of PBST per well before the addition of 50 μL of ECL substrate solution. Plates were read on a TECAN Infinite M1000 Pro microplate reader.

### QUANTIFICATION AND STATISTICAL ANALYSIS

The 50% inhibitory concentration (IC_50_) was determined using a four-parameter non-linear regression on normalised (cultures without addition of lipopeptides) and transformed percentages. Statistical analyses were performed in GraphPad Prism 10.

## Acknowledgements

This work was supported by the National Institute of Allergy and Infectious Diseases of the National Institutes of Health under award number R01AI176833 (to M.P.). The content is solely the responsibility of the authors and does not necessarily represent the official views of the National Institutes of Health.

## Author Contributions

Conceptualization, [A.D., M.P., C.A.A.]; methodology, [A.D., K.H., D.L.]; investigation, [A.D., K.H., D.L., K.S.S., M.H.L.V.]; formal analysis, [A.D., K.H.]; resources, [A.M., R.D.d.V., R.L.d.S., M.P., C.A.A.]; writing original draft, [A.D., K.H. C.A.A.]; writing review and editing, all authors; supervision, [A.M., R.D.d.V., R.L.d.S., M.P., C.A.A.]; funding acquisition, [M.P., R.D.d.V., R.L.d.S., C.A.A.].

## Data Availability

All data reported in this paper will be shared by the lead contact upon request. This paper does not report original code.

## Abbreviations

MeV: measles virus
B-LCL: immortalized B lymphoblastic cell line
F: fusion protein
FIP: fusion inhibitory peptide
H: hemagglutinin
HRN: heptad repeat N
HRC: heptad repeat C
6-HB: six-helix bundle
PEG: polyethylene glycol
PEG_n_: PEG linker lengths
HTD: heterodimeric lipopeptide
FHM: FIP-HRC-Cholesterol monomer
FHD: FIP-HRC- Cholesterol dimer
HD: HRC-Cholesterol dimer
IC_50_: half-maximal inhibitory concentration
FIP-FL: fluorescently labeled FIP
PK: Proteinase K
LMIC: low and middle- income
MALDI-TOF: matrix-assisted laser desorption ionization time-of-flight
SEM: standard error of the mean
SI: Supporting Information.

