## Supplemental Information for "Mechanistic Insights into Fusion Inhibitor Architecture Enable Rational Design of Functional Antiviral Lipopeptides"

**Correspondence:** Correspondence should be addressed to MP and CAA (mp3509@cumc.columbia. edu, caa238@cornell.edu).

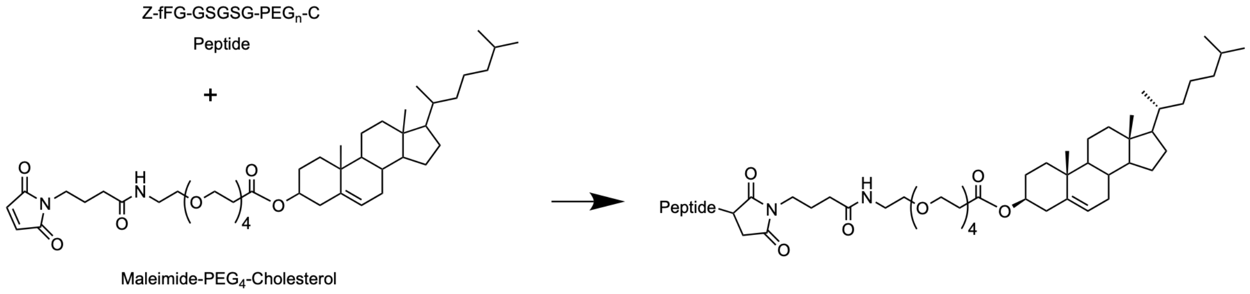


**Scheme S1.** Reaction scheme showing synthesis of the (FIP-$PEG_n$-C)-$PEG_4$-Cholesterol monomeric constructs.

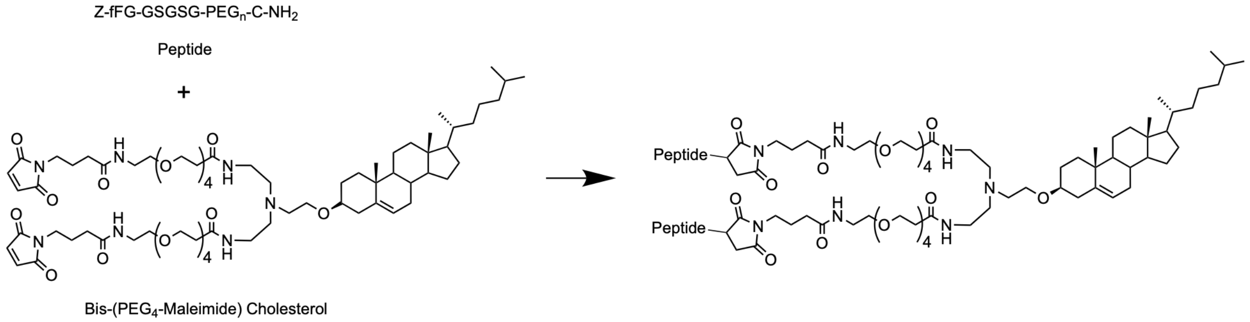


**Scheme S2.** Reaction scheme showing synthesis [(FIP-$PEG_n$-C)-$PEG_4$]$_2$-Chol homodimers.

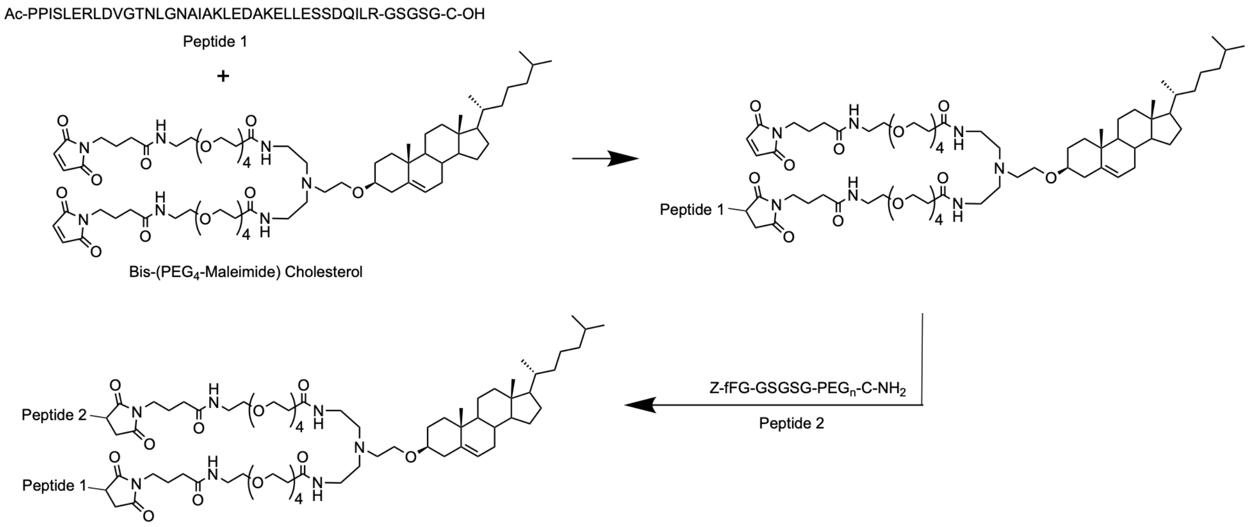


**Scheme S3.** Synthesis of the heterodimeric series ($HTD_{12}$, $HTD_{24}$, and $HTD_{36}$, respectively). (A) Step 1: Reaction scheme showing the synthesis of [(Peptide 1(HRC)-$PEG_4$) + (Mal-$PEG_4$)]-Chol. (B) Step 2: Reaction scheme for the synthesis of [(Peptide 2(FIP-$PEG_n$)-$PEG_4$) + (Peptide 1(HRC)-$PEG_4$)]-Chol.

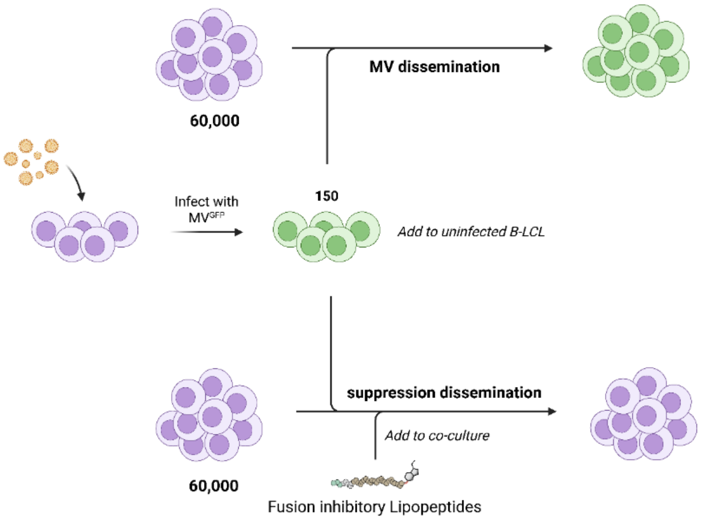


**Scheme S4.** Schematic of the MeV dissemination assay with and without fusion inhibitory lipopeptides.

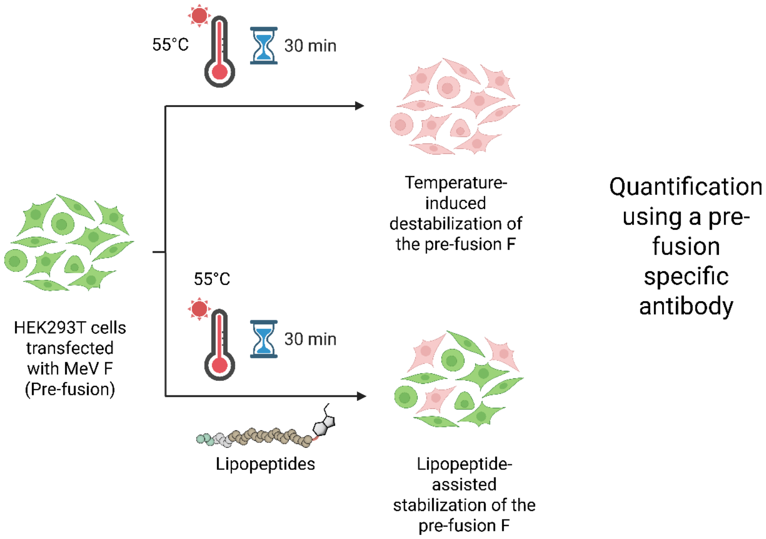


**Scheme S5.** Schematic of the pre-fusion stabilization assay

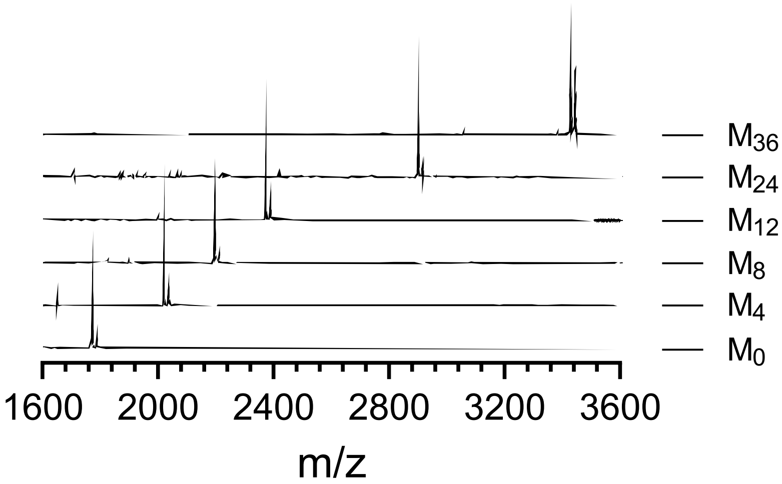


| Monomers | Expected m/z<br>$[M+H]^+$ | Observed m/z<br>($[M+Na]^+$, $[M+K]^+$) |
| --- | --- | --- |
| $M_0$ | 1750 | 1771.9, 1787.9 |
| $M_4$ | 1998.7 | 2019.2, 2035.2 |
| $M_8$ | 2174.9 | 2195.2, 2211.2 |
| $M_{12}$ | 2351.1 | 2371.5, 2387.5 |
| $M_{24}$ | 2879.7 | 2899.5, 2915.5 |
| $M_{36}$ | 3408.3 | 3427.6, 3443.6 |

**Figure S1. MALDI-TOF mass characterization of the monomeric lipopeptides, $M_0$ to $M_{36}$.**

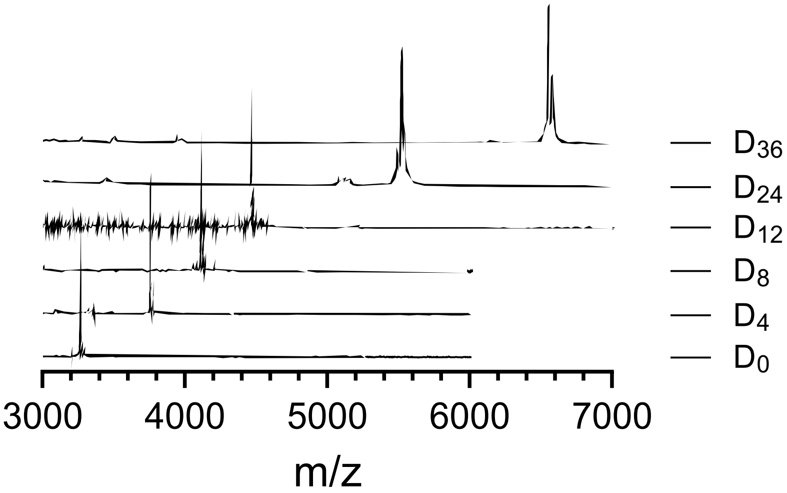


| Dimers | Expected m/z | Observed m/z | |
| --- | --- | --- | --- |
| | $[M+H]^+$ | $[M+H]^+$ | ($[M+Na]^+$, $[M+K]^+$) |
| $D_0$ | 3242.8 | - | 3263.9, 3279.9 |
| $D_4$ | 3740.0 | - | 3757.9, 3773.9 |
| $D_8$ | 4092.4 | - | 4110.6, 4126.6 |
| $D_{12}$ | 4444.8 | - | 4463.1, 4479.1 |
| $D_{24}$ | 5502.0 | - | 5525.0, 5541.0 |
| $D_{36}$ | 6559.4 | 6557.0 | 6579.5, 6595.5 |

**Figure S2. MALDI-TOF mass characterization of the homodimeric series, $D_0$ to $D_{36}$.**

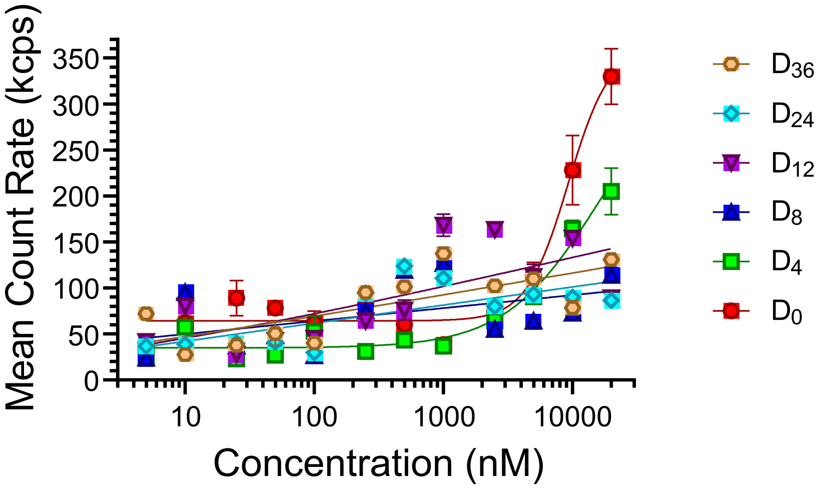


**Figure S3. CMC (of particle formation) measurement of Dn.** Mean count rate (from dynamic light scattering; DLS) as a function of the concentration for the $D_n$ series, $D_0$ to $D_{36}$. $D_0$ shows a CMC of 9.3 µM, while for $D_4$ it is about 15.8 µM. The others have higher CMC values, > 20 µM, beyond our experimental window. The mean count rate (in kcps) for PBS was 23.6 ± 9.8 (mean ± SD).

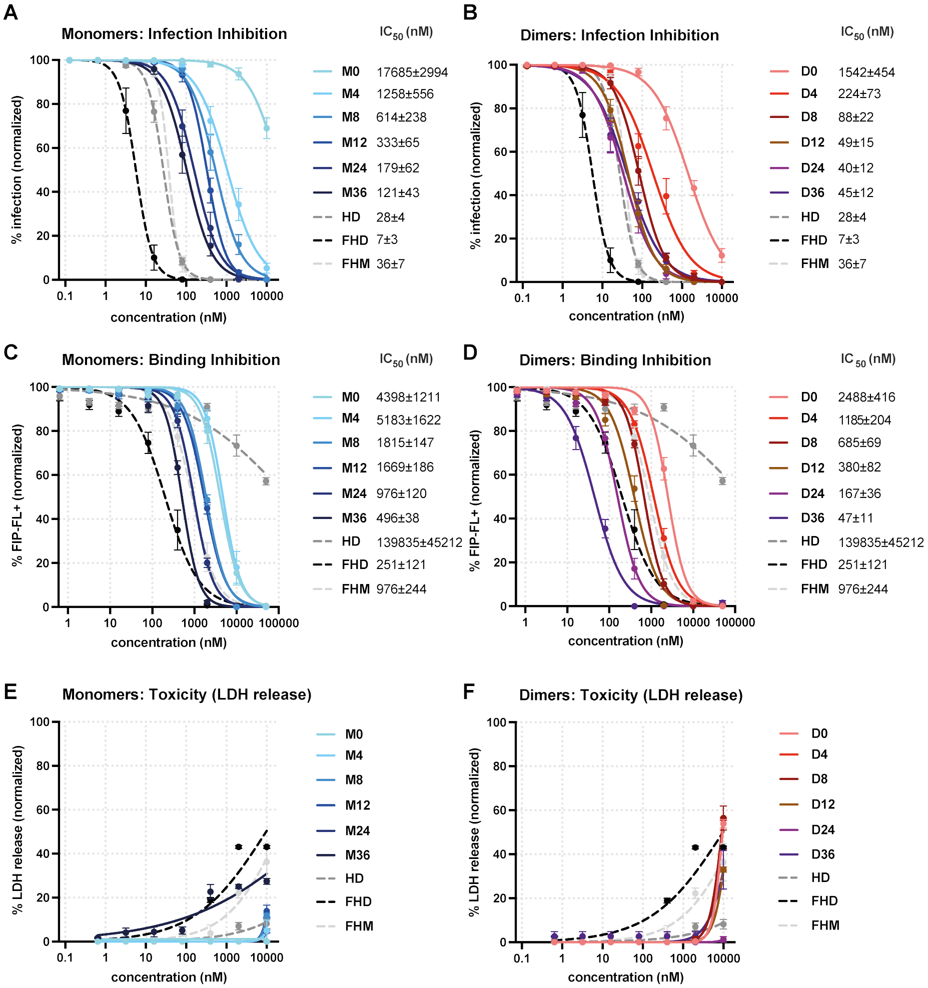


**Figure S4. Optimization of monomeric and homodimeric constructs enhances infection inhibition and competitive displacement of FIP-FL from MeV F.** (A, B) Infection inhibition assay for (A) monomeric constructs ($M_0$–$M_{36}$) and (B) dimeric constructs ($D_0$–$D_{36}$). Dose-response curves showing percent infection normalized to untreated controls. HRC-Cholesterol homodimer (HD), FIP-HRC-Cholesterol homodimer (FHD), FIP-HRC-Cholesterol monomer (FHM) serve as positive controls. (C, D) Monomeric constructs ($M_0$–$M_{36}$) and dimeric constructs ($D_0$–$D_{36}$) were assessed for their ability to displace a fluorescently labeled FIP peptide (FIP-FL) from the viral F protein. Dose-response curves show percent of remaining FIP-FL+ signal after treatment with monomeric or dimeric constructs normalized to untreated controls. HD, FHD and FHM serve as positive controls. $IC_{50}$ values for each formulation are listed in the figure in nanomolar (nM). Experiments were performed in duplicate in three independent experiments. Data represent mean ± SEM. (E, F) Cytotoxicity was assessed in BLCL treated with increasing concentrations of lipopeptides using LDH assays. Data is normalized to untreaded controls (set to 0%) and lysis controls (set to 100%) and are shown as mean ± SEM of two biological replicates.

**Table S1. Statistical analysis of infection inhibition assay of monomeric and homodimeric constructs.** IC50 values of monomeric ($M_0$–$M_{36}$) and dimeric constructs ($D_0$–$D_{36}$) (shown in **Figure 2** and **S4**) were compared with Tukeys multiple comparisons test. Table shows comparison, summary and the adjusted P value.

| Monomeric Constructs | | | Dimeric Constructs | | |
| --- | --- | --- | --- | --- | --- |
| **Tukey's multiple comparisons test** | **Summary** | **Adjusted P Value** | **Tukey's multiple comparisons test** | **Summary** | **Adjusted P Value** |
| $M_0$ vs. $M_4$ | *** | 0.0002 | $D_0$ vs. $D_4$ | * | 0.0113 |
| $M_0$ vs. $M_8$ | **** | <0.0001 | $D_0$ vs. $D_8$ | *** | 0.0003 |
| $M_0$ vs. $M_{12}$ | **** | <0.0001 | $D_0$ vs. $D_{12}$ | **** | <0.0001 |
| $M_0$ vs. $M_{24}$ | **** | <0.0001 | $D_0$ vs. $D_{24}$ | **** | <0.0001 |
| $M_0$ vs. $M_{36}$ | **** | <0.0001 | $D_0$ vs. $D_{36}$ | **** | <0.0001 |
| $M_0$ vs. HD | **** | <0.0001 | $D_0$ vs. HD | **** | <0.0001 |
| $M_0$ vs. FHD | **** | <0.0001 | $D_0$ vs. FHD | **** | <0.0001 |
| $M_0$ vs. FHM | **** | <0.0001 | $D_0$ vs. FHM | **** | <0.0001 |
| $M_4$ vs. $M_8$ | ns | 0.86 | $D_4$ vs. $D_8$ | ns | 0.6861 |
| $M_4$ vs. $M_{12}$ | ns | 0.254 | $D_4$ vs. $D_{12}$ | ns | 0.1059 |
| $M_4$ vs. $M_{24}$ | * | 0.013 | $D_4$ vs. $D_{24}$ | * | 0.036 |
| $M_4$ vs. $M_{36}$ | ** | 0.0021 | $D_4$ vs. $D_{36}$ | ns | 0.0741 |
| $M_4$ vs. HD | **** | <0.0001 | $D_4$ vs. HD | * | 0.0139 |
| $M_4$ vs. FHD | **** | <0.0001 | $D_4$ vs. FHD | **** | <0.0001 |
| $M_4$ vs. FHM | **** | <0.0001 | $D_4$ vs. FHM | * | 0.0401 |
| $M_8$ vs. $M_{12}$ | ns | 0.9601 | $D_8$ vs. $D_{12}$ | ns | 0.9139 |

| | | | | | |
|---|---|---|---|---|---|
| $M_8$ vs. $M_{24}$ | ns | 0.2102 | $D_8$ vs. $D_{24}$ | ns | 0.6357 |
| $M_8$ vs. $M_{36}$ | * | 0.041 | $D_8$ vs. $D_{36}$ | ns | 0.8387 |
| $M_8$ vs. HD | **** | <0.0001 | $D_8$ vs. HD | ns | 0.3669 |
| $M_8$ vs. FHD | **** | <0.0001 | $D_8$ vs. FHD | *** | 0.0007 |
| $M_8$ vs. FHM | *** | 0.0003 | $D_8$ vs. FHM | ns | 0.6682 |
| $M_{12}$ vs. $M_{24}$ | ns | 0.8049 | $D_{12}$ vs. $D_{24}$ | ns | 0.9996 |
| $M_{12}$ vs. $M_{36}$ | ns | 0.3083 | $D_{12}$ vs. $D_{36}$ | ns | >0.9999 |
| $M_{12}$ vs. HD | *** | 0.001 | $D_{12}$ vs. HD | ns | 0.9773 |
| $M_{12}$ vs. FHD | **** | <0.0001 | $D_{12}$ vs. FHD | ** | 0.0099 |
| $M_{12}$ vs. FHM | ** | 0.0029 | $D_{12}$ vs. FHM | ns | 0.9998 |
| $M_{24}$ vs. $M_{36}$ | ns | 0.9907 | $D_{24}$ vs. $D_{36}$ | ns | >0.9999 |
| $M_{24}$ vs. HD | * | 0.0245 | $D_{24}$ vs. HD | ns | 0.9999 |
| $M_{24}$ vs. FHD | **** | <0.0001 | $D_{24}$ vs. FHD | * | 0.0311 |
| $M_{24}$ vs. FHM | ns | 0.0715 | $D_{24}$ vs. FHM | ns | >0.9999 |
| $M_{36}$ vs. HD | ns | 0.1355 | $D_{36}$ vs. HD | ns | 0.9937 |
| $M_{36}$ vs. FHD | *** | 0.0001 | $D_{36}$ vs. FHD | * | 0.0146 |
| $M_{36}$ vs. FHM | ns | 0.327 | $D_{36}$ vs. FHM | ns | >0.9999 |
| HD vs. FHD | ns | 0.0605 | HD vs. FHD | ns | 0.0776 |
| HD vs. FHM | ns | 0.9997 | HD vs. FHM | ns | 0.9998 |
| FHD vs. FHM | * | 0.0205 | FHD vs. FHM | * | 0.0279 |

**Table S2. Statistical analysis of competitive displacement assay of monomeric and homodimeric constructs.** IC50 values of monomeric ($M_0$–$M_{36}$) and dimeric constructs ($D_0$–$D_{36}$) (shown in **Figure 3** and **S4**) were compared with Tukeys multiple comparisons test. Table shows comparison, summary and the adjusted P value.

| Monomeric constructs | | | Dimeric Constructs | | |
|---|---|---|---|---|---|
| **Tukey's multiple comparisons test** | **Summary** | **Adjusted P Value** | **Tukey's multiple comparisons test** | **Summary** | **Adjusted P Value** |
| $M_0$ vs. $M_4$ | ns | >0.9999 | $D_0$ vs. $D_4$ | ns | 0.5475 |
| $M_0$ vs. $M_8$ | ns | 0.3985 | $D_0$ vs. $D_8$ | ns | 0.0535 |
| $M_0$ vs. $M_{12}$ | ns | 0.2784 | $D_0$ vs. $D_{12}$ | ** | 0.0017 |
| $M_0$ vs. $M_{24}$ | * | 0.0174 | $D_0$ vs. $D_{24}$ | **** | <0.0001 |
| $M_0$ vs. $M_{36}$ | *** | 0.0004 | $D_0$ vs. $D_{36}$ | **** | <0.0001 |
| $M_0$ vs. HD | **** | <0.0001 | $D_0$ vs. HD | **** | <0.0001 |
| $M_0$ vs. FHD | **** | <0.0001 | $D_0$ vs. FHD | **** | <0.0001 |
| $M_0$ vs. FHM | * | 0.012 | $D_0$ vs. FHM | ns | 0.2182 |
| $M_4$ vs. $M_8$ | ns | 0.22 | $D_4$ vs. $D_8$ | ns | 0.8657 |
| $M_4$ vs. $M_{12}$ | ns | 0.144 | $D_4$ vs. $D_{12}$ | ns | 0.0989 |
| $M_4$ vs. $M_{24}$ | ** | 0.0076 | $D_4$ vs. $D_{24}$ | ** | 0.001 |
| $M_4$ vs. $M_{36}$ | *** | 0.0002 | $D_4$ vs. $D_{36}$ | **** | <0.0001 |
| $M_4$ vs. HD | **** | <0.0001 | $D_4$ vs. HD | **** | <0.0001 |
| $M_4$ vs. FHD | **** | <0.0001 | $D_4$ vs. FHD | ** | 0.0039 |
| $M_4$ vs. FHM | ** | 0.0053 | $D_4$ vs. FHM | ns | 0.9987 |
| $M_8$ vs. $M_{12}$ | ns | >0.9999 | $D_8$ vs. $D_{12}$ | ns | 0.7394 |

| | | | | | |
|---|---|---|---|---|---|
| $M_8$ vs. $M_{24}$ | ns | 0.713 | $D_8$ vs. $D_{24}$ | * | 0.0206 |
| $M_8$ vs. $M_{36}$ | * | 0.0408 | $D_8$ vs. $D_{36}$ | **** | <0.0001 |
| $M_8$ vs. HD | **** | <0.0001 | $D_8$ vs. HD | **** | <0.0001 |
| $M_8$ vs. FHD | *** | 0.0003 | $D_8$ vs. FHD | ns | 0.0728 |
| $M_8$ vs. FHM | ns | 0.6071 | $D_8$ vs. FHM | ns | 0.9962 |
| $M_{12}$ vs. $M_{24}$ | ns | 0.8437 | $D_{12}$ vs. $D_{24}$ | ns | 0.4183 |
| $M_{12}$ vs. $M_{36}$ | ns | 0.0666 | $D_{12}$ vs. $D_{36}$ | *** | 0.0005 |
| $M_{12}$ vs. HD | **** | <0.0001 | $D_{12}$ vs. HD | **** | <0.0001 |
| $M_{12}$ vs. FHD | *** | 0.0004 | $D_{12}$ vs. FHD | ns | 0.7886 |
| $M_{12}$ vs. FHM | ns | 0.7539 | $D_{12}$ vs. FHM | ns | 0.3034 |
| $M_{24}$ vs. $M_{36}$ | ns | 0.646 | $D_{24}$ vs. $D_{36}$ | * | 0.0476 |
| $M_{24}$ vs. HD | **** | <0.0001 | $D_{24}$ vs. HD | **** | <0.0001 |
| $M_{24}$ vs. FHD | ** | 0.0091 | $D_{24}$ vs. FHD | ns | 0.999 |
| $M_{24}$ vs. FHM | ns | >0.9999 | $D_{24}$ vs. FHM | ** | 0.0041 |
| $M_{36}$ vs. HD | **** | <0.0001 | $D_{36}$ vs. HD | **** | <0.0001 |
| $M_{36}$ vs. FHD | ns | 0.3009 | $D_{36}$ vs. FHD | * | 0.0131 |
| $M_{36}$ vs. FHM | ns | 0.7494 | $D_{36}$ vs. FHM | **** | <0.0001 |
| HD vs. FHD | **** | <0.0001 | HD vs. FHD | **** | <0.0001 |
| HD vs. FHM | **** | <0.0001 | HD vs. FHM | **** | <0.0001 |
| FHD vs. FHM | * | 0.0132 | FHD vs. FHM | * | 0.0155 |

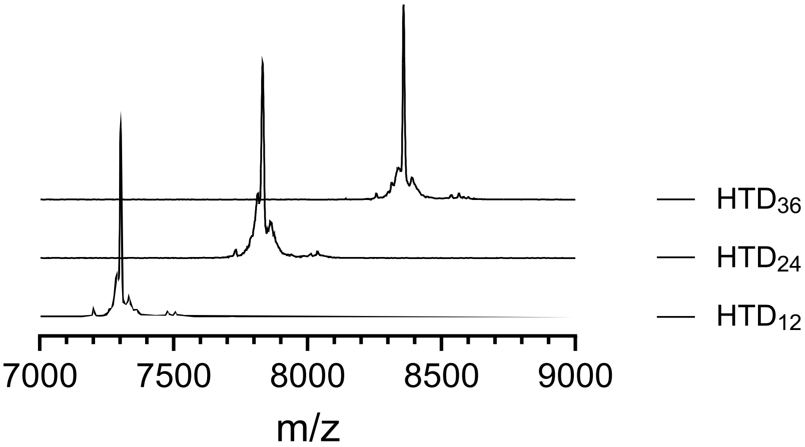


| Heterodimeric Compound | Expected m/z $[M+H]^+$ | Observed m/z $[M+H]^+$ |
| --- | --- | --- |
| HTD12 | 7302.7 | 7303.0 |
| HTD24 | 7831.3 | 7833.0 |
| HTD36 | 8359.9 | 8359.0 |

**Figure S5. MALDI-TOF mass Characterization of the heterodimeric series, $HTD_{12}$ to $HTD_{36}$.**

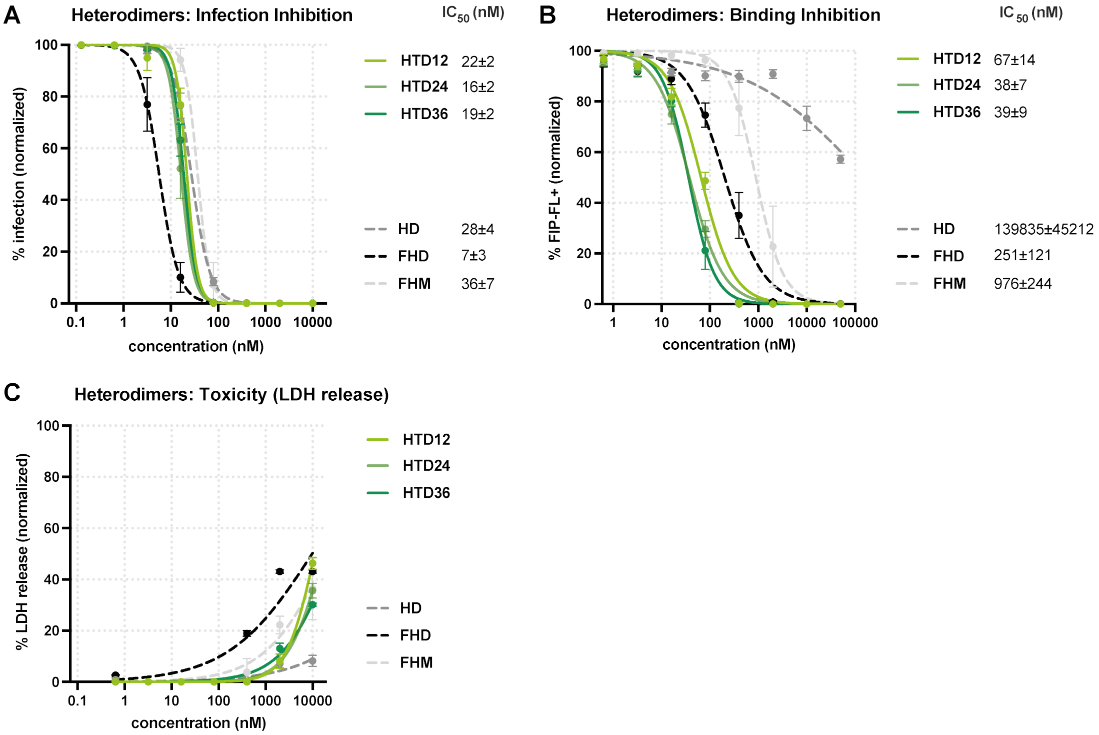


**Figure S6. Antiviral activity and cell-based binding competition of HTD constructs**. (A) Infection inhibition assay for the heterodimeric constructs ($HTD_{12, 24, \text{and } 36}$). Dose-response curves showing percent infection normalized to untreated controls. HRC-Cholesterol homodimer (HD), FIP-HRC-Cholesterol homodimer (FHD), FIP-HRC-Cholesterol monomer (FHM) serve as positive controls. (B) Heterodimeric constructs ($HTD_{12, 24, \text{and } 36}$) were assessed for their ability to displace a fluorescently labeled FIP peptide (FIP-FL) from the MeV F. Dose-response curves show percent of remaining FIP-FL+ signal after treatment with heterodimeric constructs normalized to untreated controls. HD, FHD and FHM serve as positive controls. $IC_{50}$ values for each formulation are listed in the figure in nanomolar (nM). Experiments were performed in duplicate in three independent experiments. Data represent mean ± SEM. (C) Cytotoxicity was assessed in BLCL treated with increasing concentrations of lipopeptides using LDH assays. Data is normalized to untreaded controls (set to 0%) and lysis controls (set to 100%) and are shown as mean ± SEM of two biological replicates.

**Table S3. Statistical analysis of antiviral potency and cell-based binding competition of heterodimeric constructs.** IC50 values (shown in **Figure 4** and **S6**) of heterodimeric constructs ($HTD_{12, 24, \text{and } 36}$) were compared with Tukeys multiple comparisons test. Table shows comparison, summary and the adjusted P value.

| Antiviral Potency | | | Cell-based binding competition | | |
|---|---|---|---|---|---|
| **Tukey's multiple comparisons test** | **Summary** | **Adjusted P Value** | **Tukey's multiple comparisons test** | **Summary** | **Adjusted P Value** |
| $HTD_{12}$ vs. $HTD_{24}$ | ns | 0.901 | $HTD_{12}$ vs. $HTD_{24}$ | ns | 0.782 |
| $HTD_{12}$ vs. $HTD_{36}$ | ns | 0.9931 | $HTD_{12}$ vs. $HTD_{36}$ | ns | 0.7853 |
| $HTD_{12}$ vs. HD | ns | 0.9656 | $HTD_{12}$ vs. HD | **** | <0.0001 |
| $HTD_{12}$ vs. FHD | ** | 0.0077 | $HTD_{12}$ vs. FHD | ns | 0.1403 |
| $HTD_{12}$ vs. FHM | ns | 0.6017 | $HTD_{12}$ vs. FHM | *** | 0.0005 |
| $HTD_{24}$ vs. $HTD_{36}$ | ns | 0.996 | $HTD_{24}$ vs. $HTD_{36}$ | ns | >0.9999 |
| $HTD_{24}$ vs. HD | ns | 0.497 | $HTD_{24}$ vs. HD | **** | <0.0001 |
| $HTD_{24}$ vs. FHD | * | 0.043 | $HTD_{24}$ vs. FHD | * | 0.0163 |
| $HTD_{24}$ vs. FHM | ns | 0.1594 | $HTD_{24}$ vs. FHM | **** | <0.0001 |
| $HTD_{36}$ vs. HD | ns | 0.7677 | $HTD_{36}$ vs. HD | **** | <0.0001 |
| $HTD_{36}$ vs. FHD | * | 0.019 | $HTD_{36}$ vs. FHD | * | 0.0165 |
| $HTD_{36}$ vs. FHM | ns | 0.3207 | $HTD_{36}$ vs. FHM | **** | <0.0001 |
| HD vs. FHD | ** | 0.0022 | HD vs. FHD | **** | <0.0001 |
| HD vs. FHM | ns | 0.9541 | HD vs. FHM | **** | <0.0001 |
| FHD vs. FHM | *** | 0.0006 | FHD vs. FHM | * | 0.0365 |

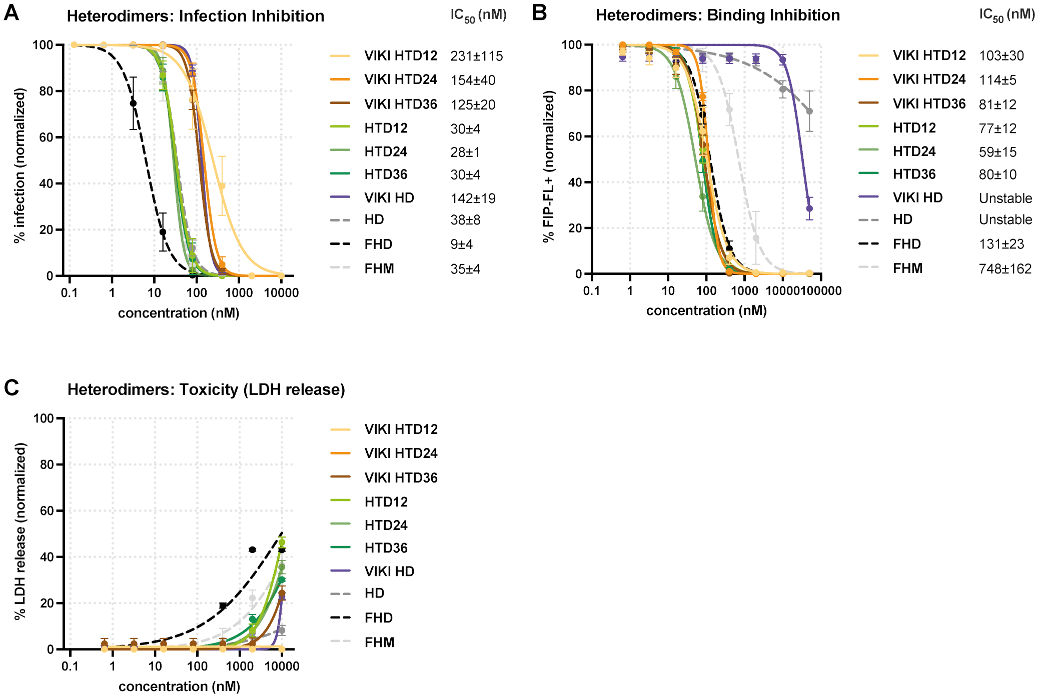


**Figure S7. Antiviral activity and cell-based binding competition of MV HRC and VIKI HRC-based heterodimeric constructs**. (A) Infection inhibition assay for the MV HRC heterodimeric constructs ($HTD_{12, 24, \text{ and } 36}$) and VIKI HRC heterodimeric constructs (VIKI $HTD_{12, 24, \text{ and } 36}$). Dose-response curves showing percent infection normalized to untreated controls. HRC-Cholesterol homodimer (HD), FIP-HRC-Cholesterol homodimer (FHD), FIP-HRC-Cholesterol monomer (FHM) serve as positive controls. (B) MV HRC heterodimeric constructs ($HTD_{12, 24, \text{ and } 36}$) and VIKI HRC heterodimeric constructs (VIKI $HTD_{12, 24, \text{ and } 36}$) were assessed for their ability to displace a fluorescently labeled FIP peptide (FIP-FL) from the MeV F. Dose-response curves show percent of remaining FIP-FL+ signal after treatment with heterodimeric constructs normalized to untreated controls. HD, FHD and FHM serve as positive controls. $IC_{50}$ values for each formulation are listed in the figure in nanomolar (nM). Experiments were performed in duplicate in three independent experiments. Data represent mean ± SEM. (C) Cytotoxicity was assessed in BLCL treated with increasing concentrations of lipopeptides using LDH assays. Data is normalized to untreaded controls (set to 0%) and lysis controls (set to 100%) and are shown as mean ± SEM of two biological replicates.

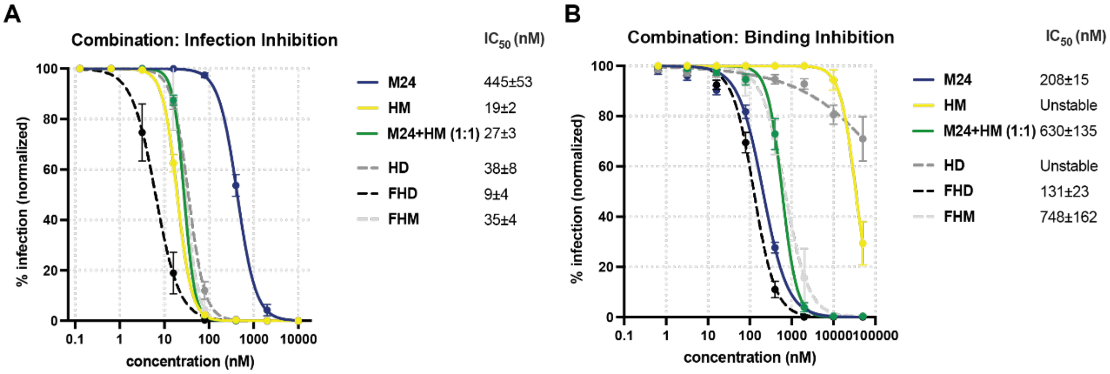


**Figure S8. Antiviral activity and cell-based competition of the equimolar mixture of $M_{24}$with (MV HRC)-$PEG_4$-Chol (HM).** (A) Infection Inhibition assay mixtures of the mixture of $M_{24}$ and HM (1:1 ratio) compared to single-component controls ($M_{24}$ and HM). Dose-response curves showing percent infection normalized to untreated controls. HRC-Cholesterol homodimer (HD), FIP-HRC-Cholesterol homodimer (FHD), FIP-HRC-Cholesterol monomer (FHM) serve as positive controls. (B) The mixture of $M_{24}$ and HM (1:1 ratio) were compared to single-component controls ($M_{24}$ and HM) in their ability to displace a fluorescently labeled FIP peptide (FIP-FL) from the MeV F. Dose-response curves show percent of remaining FIP-FL+ signal after treatment with heterodimeric constructs normalized to untreated controls. HD, FHD and FHM serve as positive controls. $IC_{50}$ values for each formulation are listed in the figure in nanomolar (nM). Experiments were performed in duplicate in three independent experiments. Data represent mean ± SEM.

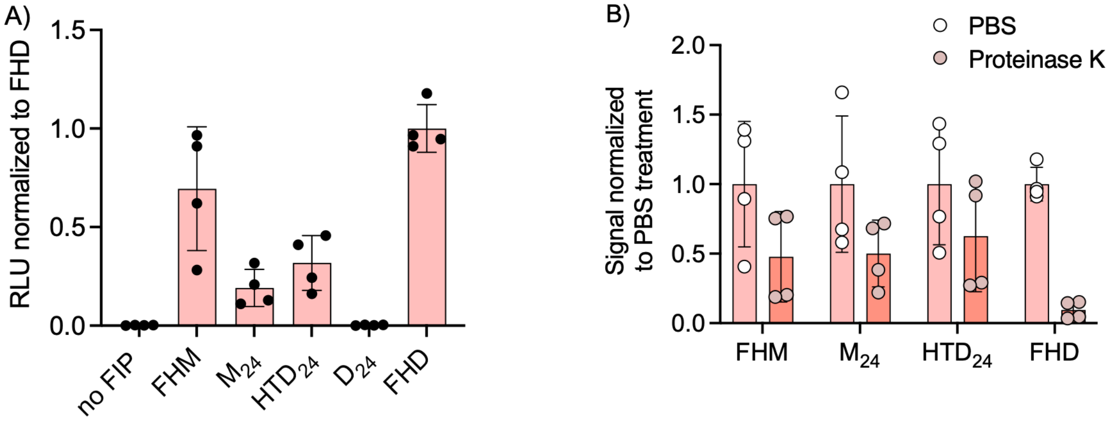


**Figure S9. Proteolytic stability of lipopeptide constructs.** (A) Overall binding of constructs on PolySorb β-CD ELISA plates. (B) Proteolytic stability of FHM, M24, $HTD_{24}$ and FHD upon exposure to Proteinase K.
